# When graphs become maps: Evidence for spatial biases in relational inference

**DOI:** 10.64898/2026.12.18.775198

**Authors:** Timon Kunze, Mona M. Garvert, Davide Crepaldi

## Abstract

Relational memory may be organized as a graph, capturing only patterns of connectivity; or as a map, embedding items in a continuous and low-dimensional Euclidean space. Because these formats support distinct inferences and predict different forms of generalization and error, we ask whether they coexist in human memory and whether spatial structure shapes non-spatial, graph-based reasoning implicitly.

Across two behavioral experiments, we show that reasoning about path lengths in a learned graph is systematically biased by the two-dimensional layout space from which it was learned even though space was irrelevant and—in approximately half of the trials—detrimental to task performance. In the first experiment, this bias emerged despite random rotations of the graph layout during learning trials, which preserved pairwise spatial distances while preventing a stable reference frame. In the second experiment, the bias persisted even when spatial layouts varied randomly across trials preventing any consistent spatial input. Both experiments further suggested that the spatial structure was subject-specific to a considerable extent.

These findings demonstrate that spatial representations constitute a parallel and spontaneously constructed organizational format for relational knowledge that directly shapes inference. It places constraints on cognitive and computational models that assume relational knowledge is represented independently of geometry and may explain persistent reasoning errors and individual differences.

**Author summary:** As humans, we easily remember who is connected to whom, or how places and ideas link together. But do we remember such relational structures only in terms of their connections, as in graphs, or do we rather embed these connections in space, as in diagrams and maps? The question matters because the way relations are represented in memory directly shapes how we reason, draw inferences, and sometimes make systematic mistakes. For example, maps allow shortcuts, which graphs do not.

Here we show that when people learn a simple graph from visual layouts, they do not only remember which item is connected to which. Instead, even when the visual layouts rotate or change randomly, they also impose a spatial organization on the graph, which later biases their reasoning. Strikingly, this spatial bias emerges even though the layouts are irrelevant to the task, and, in the second experiment, even inconsistent across trials.

Since spatial information can influence reasoning even when unreliable or unhelpful, our findings suggest that human brains naturally rely on space to organize memory.

## Introduction

Relational memory enables flexible reasoning about how elements in the world are connected—who knows whom, which concepts depend on which others, or how locations are linked [1]. The most straightforward representational format for abstract relational knowledge is a *cognitive graph*, in which items correspond to nodes, relations to edges, and inference is structural, i.e. solely depending on the recognition of connectivity patterns in-between items.

Historically, *cognitive maps* were, however, proposed first. In part because of their close link to real-world animal navigation: When Edward Tolman demonstrated that rats navigating a star maze could take novel shortcuts to a food source from unfamiliar starting positions, this implied the existence of allocentric spatial, i.e. map-like, representations [2]. The discovery of spatially modulated neurons established cognitive map theories further—anchoring them at first to the hippocampus [3], and later also to its input-output hub, the entorhinal cortex [4, 5]. Subsequent discoveries showed that hippocampal-entorhinal circuits generalize spatial coding to non-navigational but continuous and task-relevant dimensions [6, 7]. The key advantage of spatial representations is their coherent and approximately Euclidean structure, which naturally supports flexible inferences without direct experience, such as short-cutting and detouring [8, 9].

Despite the success of cognitive map accounts, a spatial format of relational memory is not strictly necessary (nor sufficient) [15–17] to describe human behavior. It is not sufficient because even navigational behavior frequently departs from Euclidean geometry: distance and angle estimates are often distorted or inconsistent [10–12], yet navigation remains effective, including in locally inconsistent environments [13, 14]. It is not necessary because non-spatial relational memory tasks—ranging from simple transitive inference among two sets of pairwise relations [18, 19], to structural inferences over larger graphs [20] learned from temporal or probabilistic sequences [21–23]—can be more parsimoniously explained by computations operating directly over the discrete relational structure. In such cognitive graphs, distance is defined not by Euclidean geometry but by connectivity alone, that is, for instance, by the length of the shortest path between items measured by the number of edges between them. While cognitive maps can in principle support graph-based inference, they do so only after embedding the relational structure into a low-dimensional space—either post-hoc by minimizing distortions between pairwise path distances as in multidimensional scaling [24] or related objectives [25, 26]; or gradually through learning when connectivity is sufficiently dense and low-dimensional [27, 28]. Such an additional embedding step is not required under connectivity-based accounts, but it may confer distinct advantages—for example, by supporting more flexible spatial inferences. When and how humans embed graphs in space remains an open question [29]. To examine this issue, we tested whether a spatial graph layout systematically influences relational inference, even when it is irrelevant to the task.

In two behavioral experiments, participants learned a graph (8 nodes, 7 edges) from visual displays and were required to judge which of two paths between items was shorter in terms of the number of intervening edges. Across the experiments, graph connectivity was held constant while only the spatial layout, presented during learning, was manipulated. In Experiment 1, the layout was stable up to random rotation, preserving pairwise Euclidean distances while eliminating a fixed external reference frame. In Experiment 2, the layout was randomized on every trial, thereby eliminating any consistent spatial structure during learning.

We hypothesized that participants in both experiments would successfully learn the graph’s connectivity, yet their path-length judgments would show systematic biases driven by spatial structure. Critically, if spatial representations play an essential role in organizing relational knowledge and inference—as posited by cognitive map theory [3, 30, 31]—such distortions should persist not only in Experiment 1 where spatial layout information remained consistent during learning, but also in Experiment 2 where it was entirely uninformative.

## Experiment 1

### Materials and methods

#### Participants

Fifty-eight participants were recruited in two batches of about 30 participants each via Prolific.com between 29 August 2024 and 28 April 2025. All reported normal color vision, were fluent speakers in English using it as their primary language, and had an approval score between 99–100% on the platform. Participants were compensated once at the recommended rate of £9 per hour after completing both experiment sessions on Days 1 and 2, based on the median completion time across all participant in a batch.

Twelve participants were excluded for responding “Yes” or “Maybe” (rather than “No”) in the final trial of the experiment when asked whether they had used any form of documentation to assist in solving the task, such as note-taking or screenshotting. This exclusion criterion ensured that the data exclusively reflected memory performance. An additional six participants were excluded due to missing data on Day 1, Day 2, or both sessions. Thus, the sample size amounted to 40 participants (18 female, 22 male; *M*_age_ = 35.6; *SD*_age_ = 12.1; age range = 20–63).

For analyses based on one task, termed “Arena task” in the following, we had to exclude an additional 7 participants of the first batch for not connecting the graph such that each node was reachable (only for the second batch we introduced this as a necessary requirement for participants), resulting in a final sample size of 33 participants (14 female, 19 male; *M*_age_ = 37.6, *SD*_age_ = 12.3, age range 20–63 years).

The study was approved by the SISSA Ethics Committee, and all participants provided informed consent prior to participation.

#### Experimental design

The experiment was structured into separate learning and testing phases conducted over two days, with an overnight consolidation period between sessions.

The graph to be learned was a symmetric tree with 8 nodes and 7 edges (Fig 1a, left), following considerations outlined in S1 Text. In this graph, any pair of non-adjacent nodes was linked through shortest paths spanning 2, 3, 4, or 5 edges— measure to which we refer as pairwise *path distance* in the following (Fig 1a, right). The graph comprised eight node pairs with a path distance 2, eight with a path distance 3, four with a path distance 4, and one with a path distance 5. A two-dimensional scaled version [24] of the path distance matrix—minimizing the discrepancy between high-dimensional pairwise distances and the two-dimensional embedding—is shown in Fig 1a (inset).

**Fig 1.**
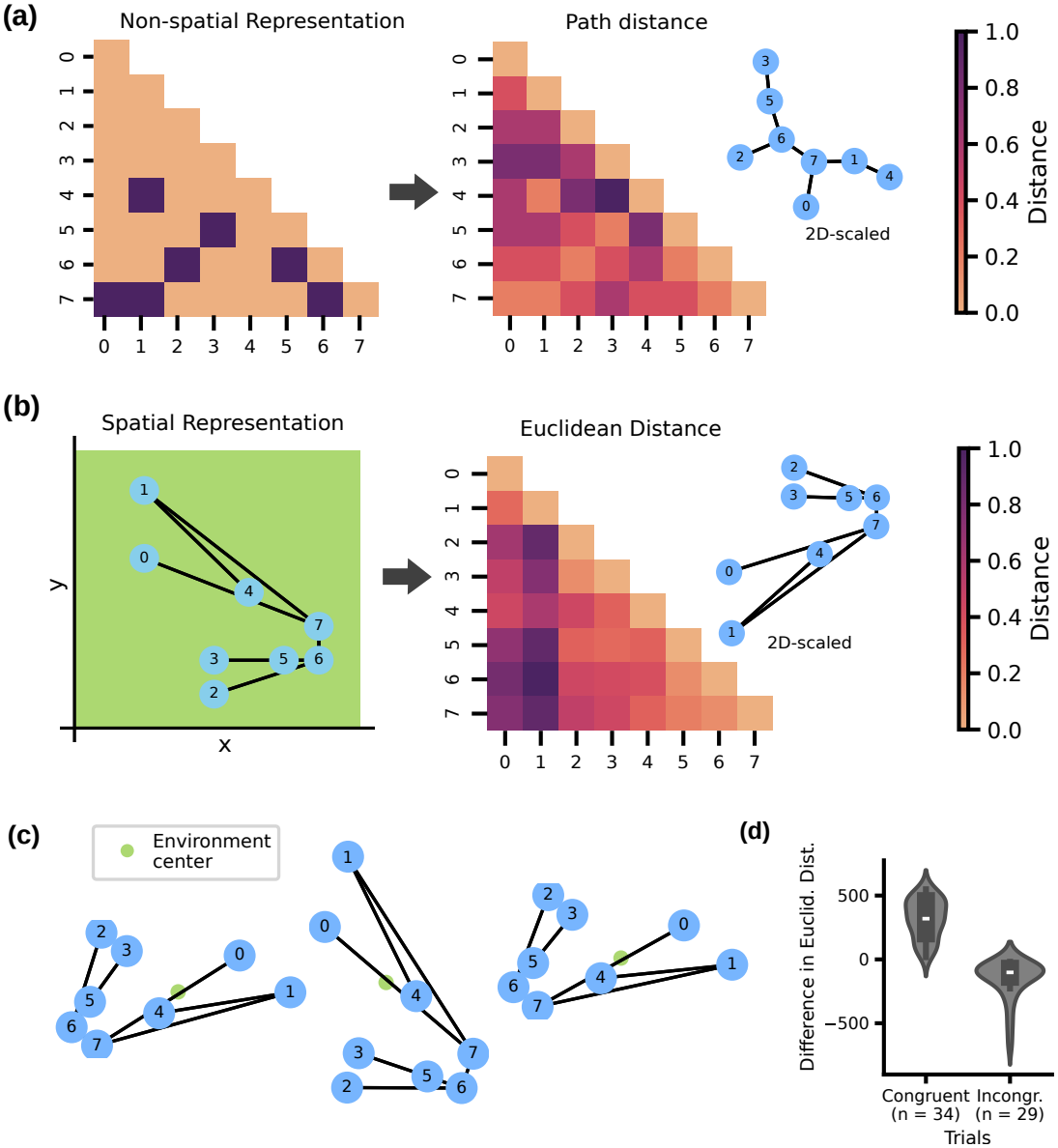
Graph and graph layout used in the experiment. **(a)** Non-spatial graph representation as an unweighted adjacency matrix (left). Counting the number of edges along the shortest path between each pair of nodes gives an unweighted path distance matrix (right). The inset depicts a two-dimensional scaled version of the path distance matrix. **(b)** Spatial representation of the same graph, using the task layout. (left). Measuring the straight-line distance between each pair of nodes gives an Euclidean distance matrix (right). The inset depicts a two-dimensional scaled version of this matrix, the spatial representation up to rotation. **(c)** Examples of three randomly rotated graph layouts around the environment center. **(d)** Trial distribution in the Path-choice task, categorized by congruency, and as a function of Euclidean distance difference between two paths.

The graph layout was selected to avoid edge crossings while minimizing the correlation between pairwise *Euclidean distances*—that is, the straight-line distances between all node pairs in the layout—and path distances in the graph (*ρ* = 0.11; Fig 1b; S1 Text). Rotations of the graph layout were specified by an angle randomly sampled from a uniform distribution over [0, 2*π*] and applied to the center of the green environment (Fig 1c).

#### Day 1 Learning tasks

##### Learning task

On the first day, participants completed a *Learning task* designed to teach participants which nodes in the graph were connected using a statistical learning framework with attention checks.

Nodes of the graph were represented as flowers in a green, square environment (900 *×* 900 pixels) and were only distinguishable by their color, which was randomized across participants. Edges were illustrated to participants by the movement of an animated bee flying from one flower to another (Fig. Figure 2a). All nodes were always visible, but each learning trial depicted only one edge that connected two nodes directly.

**Fig 2.**
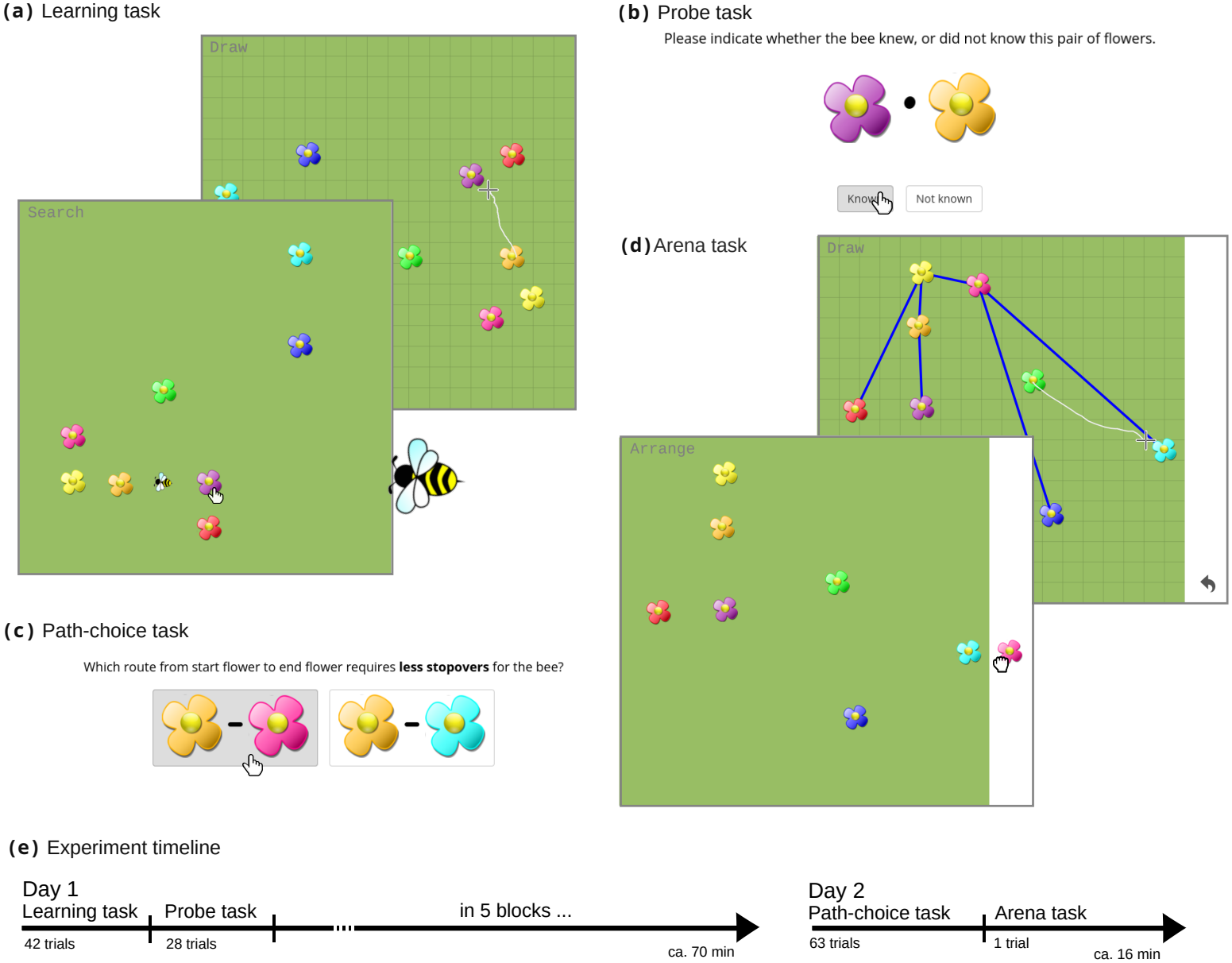
Visualization of the experiment timeline and the four tasks used in the experiments. On Day 1, **(a)** participants learned the connections between nodes by observing a bee fly between two flowers on each trial. **(b)** After each learning block, accuracy was assessed in the Probe task, in which participants indicated whether a given connection was known or unknown. On Day 2, **(c)** Participants completed the Path-choice task, which they recalled the graph and selected the shorter of two presented paths. **(d)** Finally, in the Arena task, participants first arranged the nodes within the environment as they saw fit and then connected them based on their memory of the bee’s flights. **(e)** Experimental timeline with approximate task durations.

During each trial, participants first searched for a bee hidden at random in one of the flowers by clicking on the flowers individually. When they clicked the correct flower, the bee appeared and flew in a straight line to another flower, where it hid again. The flower layout then rotated randomly, and participants were asked to reproduce the bee’s trajectory by redrawing it with the mouse. This procedure was designed to ensure close attention to the bee’s flight: only a correct reproduction caused the drawn line to turn green and allowed the experiment to proceed to the next trial. If the trajectory was reproduced incorrectly, the line turned red, and participants were required to make up to 12 attempts to identify the correct path before continuing, thereby imposing a performance-contingent time cost. To further encourage engagement, participants received feedback after each block on their first-attempt drawing accuracy, reported as a percentage. Between successive trials, the layout rotated randomly again.

The task comprised 42 trials per block, with all seven edges presented three times in each direction in random order. Participants completed five blocks, for a total of 210 learning trials. To facilitate learning, they were told that the direction of the bee’s movement was irrelevant. Crucially, however, they were not informed that the task involved graph memorization or that it was a memory experiment, in order to discourage participants from note-taking.

##### Probe Task

Between each learning block, participants completed a two-alternative forced-choice (2AFC) *Probe task* designed to assess their learning progress.

In each trial, participants were shown a pair of flowers and asked to indicate whether the bee previously flew that connection (Figure 2b). If so, it was to be classified as a “known connection”; otherwise, as an “unknown connection.”

The task comprised 28 trials: all 14 known connections, and 14 unknown connections, randomly sampled for each participant from all 42 unconnected pairs. Participants’ choices were recorded on every trial.

#### Day 2 Memory tasks

##### Path-choice task

On the second day, participants first completed a 2AFC *Path-choice task*. This task assessed participants’ ability to retrieve the learned graph from memory and allowed us to evaluate spatial biases in a context in which spatial information was unnecessary—and, in nearly half of the trials, even misleading.

As explained in the task instructions, participants were shown two paths connecting nodes that were not directly linked. One path was shorter and the other longer in terms of path distance—illustrated as the number of flowers traversed—and were asked to select the shorter path (Fig 2c). The cover story specified that the bee could reach a unconnected flower only by chaining together multiple known connections and making a “stopover” at each intermediate flower. Participants were instructed to count these stopovers and select the path with fewer.

Each path pair differed by exactly one edge in path length but the Euclidean layout distance varied independently. Among the 63 path pairs tested, 34 were congruent, with both distances favoring the same option, and 29 were incongruent, with path distance favoring one option and Euclidean distance favoring the other (Fig 1d).

We gave no feedback to participants, and recorded their choices in each trial.

##### Arena task

Participants subsequently completed the *Arena task* which provided a decidedly spatial measure of graph memory, alongside an additional measure of remembered connectivity. Administering the Arena task after the Path-choice task minimized the risk that explicit reconstruction would influence choices in the previous task.

Participants completed two parts in this task (Fig 2d). First, they freely arranged the flowers by dragging and dropping them into a configuration they considered appropriate. Although we expected participants to attempt to reconstruct the spatial layout encountered during learning, we did not instruct them to do so explicitly. Once satisfied with their arrangement, participants advanced to the second part, in which they were asked to draw all the connections between flowers they remembered. For the second batch of approximately 30 participants, we introduced a procedural adjustment to ensure full graph connectivity. Specifically, participants were required to confirm that the bee could reach every flower and, if not, to add any missing connections before proceeding. This adjustment was introduced to ensure that all path distances were well defined, a prerequisite for subsequent data analysis.

We recorded spatial coordinates of each flower placement and all drawn connections.

##### Free responses

After each of the four tasks in batch 1 and after each Day 2 task in batch 2, participants were asked to describe the strategies used. Their responses are provided in the appendix (S2 Text).

#### Timeline

On Day 1, participants completed five blocks of the Learning Task, each followed by a Probe Task to assess learning progress. The full Day 1 session lasted a median of approximately 1.1 hours. Participants were instructed to begin the Day 2 session shortly after receiving a follow-up link, which was sent 16 hours after they completed Day 1. On Day 2, participants recalled the graph structure from memory and completed the Path-choice and Arena tasks. This session was shorter, lasting approximately 16 minutes (Fig 2e).

#### Software

The experiment was implemented in JavaScript using the library jsPsych [32, 33], the creative coding library p5.js (p5js.org/), and a jspsych-p5js-plugin for their integration (github.com/Andre3582/jspsych-p5js-plugin). It was deployed on a public server hosted in Germany (uberspace.de/en/). All analyses were conducted using Python 3.12.0 using the R-inspired packages pingouin [34] for statistics, and pymer4 [35] for generalized and linear mixed-effects models, along with standard data processing and visualization libraries. The code is available at 10.5281/zenodo.19472491, the data at 10.5281/zenodo.19472209.

#### Data analysis

Accuracy of responses in the Probe and Path-choice tasks was evaluated using two-sided *t*-tests. For all comparisons, we report 95% confidence intervals; Cohen’s d, and Bayes factors (Cauchy prior, r=0.707) only when in doubt. For the Arena task, Spearman correlations between distance matrices were computed per participant, summarized as their mean 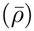, and tested against zero with two-sided one-sample *t*-tests. Correlations from the same participants were compared with two-sided Wilcoxon signed-rank tests (effect size: rank-biserial correlation *r*), and correlations between experiments with Welch *t*-tests on Fisher *z*-transformed coefficients.

Choices in the Path-choice task were modeled using logistic mixed-effects models with random intercepts for participants. Choices were coded 0 (right) and 1 (left). Fixed effects were z-scored right-minus-left differences (Δdist = dist_*R*_ *−* dist_*L*_) in path distance (edge count), Euclidean distance (direct distance in the environment), and color distance (based on the CIEDE2000 color difference formula [36]). No interaction terms were included. Multicollinearity checks (moderate correlations and VIFs ¡ 3) indicated reliable estimates. Parameters were estimated via maximum likelihood, and significance was tested with Wald *z*-tests under parametric assumptions. Full logistic model details are reported in the Supplementary (S1 Table). Responses in the Arena task in the form of pairwise subjective path and Euclidean distances were modeled using linear mixed-effects models with random intercepts for participants, no interactions, and z-scored pairwise path, Euclidean and color distances. Maximum-likelihood estimation and Wald *t*-tests were used. Full linear model details are likewise in the Supplementary (S2 Table).

## Results

### Reliable learning of pairwise connections

In the Probe task on Day 1, participants accurately identified which pairs of adjacent nodes had been connected during learning with a mean accuracy of 68.6% (t(39) = 10.0, *p <* .001, 95% CI [0.65, 0.72]; Fig 3a, left), and increasing accuracy across blocks (Fig 3a, right), indicating that participants had learned the connections successfully.

**Fig 3.**
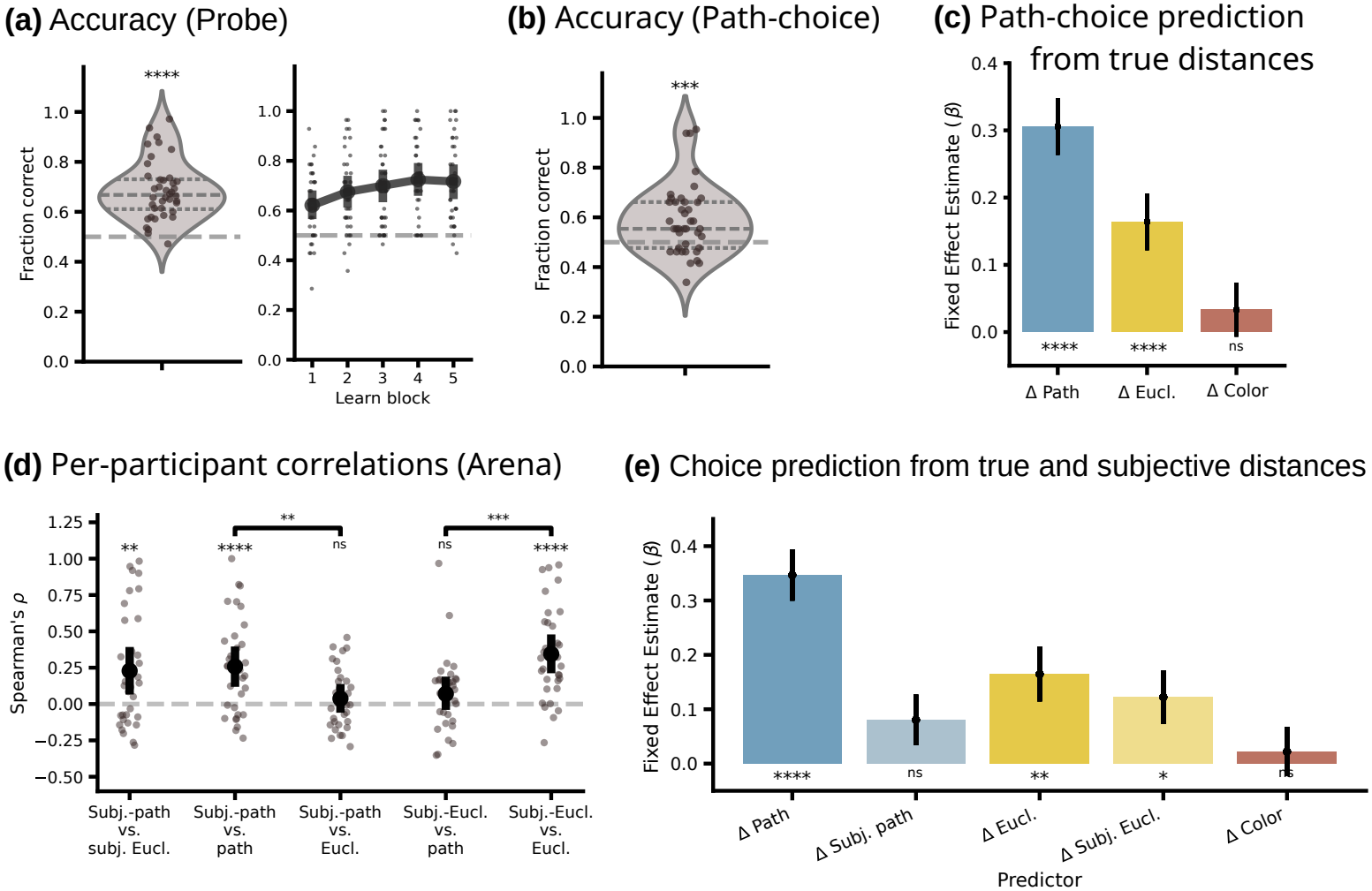
Experiment 1 results. **(a)**, Accuracy in the Probe task was well above chance and increased across learning blocks. **(b)** Accuracy in the Path-choice task was less but still reliably above chance. **(c)** In a logistic mixed-effects model, both path and Euclidean distance differences between nodes significantly predicted left–right path choices, whereas color (included as a control) did not. **(d)** In the Arena task, subjective path distances correlated more strongly with true path distances, whereas subjective Euclidean distances correlated more strongly with true Euclidean distances. **(e)** In a logistic mixed-effects model, subjective Euclidean but not path differences predicted path choices in addition to true path and true Euclidean distances. Small dots are individual participants. Point plots show means and 95% CIs; error bars show ±1 SE; violin plots the distribution of participant estimates with median (dashed line) and interquartile range (dotted line). Significance: ^ns^not significant, ^+^*p <* .10, \**p <* .05, \*\**p <* .01, \*\*\**p <* .001, \*\*\*\**p <* .0001.

### Shortest-path judgments reflected both path distance and Euclidean distance

On Day 2, participants chose the shorter of two paths between two non-adjacent nodes more often than expected by chance (59.0%, *t*(39) = 4.05, *p <* .001, 95% CI [0.55, 0.64]; Fig 3b), indicating successful recall of the graph after the consolidation phase.

### Shortest-path judgments reflected both path and Euclidean distances

To test whether judgments were biased by the spatial layout, we fitted a logistic mixed-effects models predicting shortest-path judgments from the differences (Δ) between right- and left-sided choices in terms of path, Euclidean, and color distance (the latter included to control for perceptual similarity), with a random intercept for participant. Path differences strongly predicted choices (*β*_ΔPath_ = 0.306 (SE = 0.04), z = 7.29, *p <* .001; OR = 1.36, 95% CI [1.25, 1.47]), but Euclidean differences also contributed substantially (*β*_ΔEucl_ = 0.16 (SE = 0.04), z = 3.88, *p <* .001; OR = 1.18, 95% CI [1.08, 1.28]). Color differences showed no effect (*β*_ΔColor_ = 0.03 (SE = 0.04), z = 0.84, *p* = .40; OR = 1.03, 95% CI [0.96, 1.12]; Fig 3c; S1 Table, Model 1).

Thus, participants primarily relied on path distance but also showed a strong bias towards Euclidean distances in the layout, despite their irrelevance to the task. The influence of Euclidean distance on shortest-path judgments could reflect either a bias during decision-making or a conflation of spatial and relational information in memory. To distinguish between these possibilities, we utilized the Arena task to obtain a more direct readout of participants’ spatial and connectivity representations.

### Arena reconstructions revealed differential effects of connectivity and space

In the Arena task, participants were instructed to position the nodes and then connect them according to the learned pairwise connections. This allowed us to extract pairwise subjective path and subjective Euclidean distances for each participant.

Subjective path distances and subjective Euclidean distances were weakly but reliably correlated (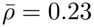, t(32) = 3.30, *p* = .002, 95% CI [0.09, 0.37]). But the two measures dissociated with respect to true distances: Subjective path distances correlated with true path distances (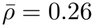, *t*(32) = 4.54, *p <* .001, 95% CI [0.14, 0.37]), but not with true Euclidean distances (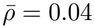, *t*(32) = 1.05, *p* = .301, 95% CI [-0.04, 0.11]). The difference was significant (*W* = 119, *p* = .003, *r* = 0.58; Fig 3d), indicating that participants connected nodes primarily according to path distance as required. Conversely, subjective Euclidean distances did not correlate with true path distances (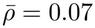, *t*(32) = 1.57, *p* = .127, 95% CI [-0.02, 0.16]) but did correlate with true Euclidean distances (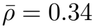, *t*(32) = 6.27, *p <* .001, 95% CI [0.23, 0.46]). The difference was likewise significant (*W* = 92, *p <* .001, *r* = *−*0.67; Fig 3d), demonstrating that participants arranged nodes according to the graph’s spatial layout when asked to position them freely.

The Arena task showed that participants retained distinguishable, though not fully independent, representations of connectivity and layout. Together, these findings suggest that the influence of Euclidean distance on shortest-path judgments may largely reflected a decision bias rather than a conflation of the two representations in memory.

### Subjective Euclidean distances explained additional variance

We next asked whether subjective distances from the Arena task explained additional variance beyond the true distances in the path choice task.

To do so, we added subjective path and subjective Euclidean differences alongside the true differences to the previous logistic model (Model 2). In this combined model (Model 3), subjective Euclidean differences emerged as a significant predictor (*β*_ΔSubjEucl_ = 0.122 (SE = 0.05), z = 2.50, *p* = .012; OR = 1.13, 95% CI [1.03, 1.24]; Fig 3e), whereas subjective path differences were non-significant, although only marginally so (*β*_ΔSubjPath_ = 0.08 (SE = 0.05), z = 1.76, *p* = .078; OR = 1.08, 95% OR [0.99, 1.19]). Model fit also improved (Δ*AIC* = 7.5; S1 Table, Model 2 vs. Model 3). By contrast, a model based on subjective differences alone showed a similar qualitative pattern to the model with true differences, but fit the data worse than the objective model (Δ*AIC* = −80; S1 Table, Model 2 vs. Model 4), consistent with subjective reconstructions being noisier estimates of the underlying structure.

Thus, subjective Euclidean differences explained additional choice-relevant variance beyond true differences, despite being weaker predictors overall. Note that the subjective estimates come from the Arena task, but they affected the Path-Choice task, which was taken earlier by the participants. This implies that the spatialization of the graph was not a by-product of the requirements of the Arena task, where participants were essentially asked to spatialize consciously. On the contrary, spatialization appears to have emerged—and have affected decisions—at least during the Path-Choice, but possibly even during learning. That this effect was specific to subjective Euclidean, rather than subjective path, differences further points to an internal spatialization of the graph in memory—an idea we pursue further in Experiment 2.

## Discussion

Experiment 1 yielded two principal insights. First, we found a robust spatial bias in shortest-path judgments, even though the layout was randomly rotated on every trial, spatial information was irrelevant to the task and misleading in half of the trials. This indicates that participants stored spatial layout information experienced during learning—along with task-relevant connectivity information. Second, participants’ spatial reconstructions in the Arena task revealed a small, but systematic subjective component in their estimates of spatial distances. This subjective component was not induced by the requirements of the Arena task itself, but was already present in participants’ representations during the earlier Path-choice task. This pattern might indicate that participants did not merely reproduce the presented spatial layout, but actively imposed an internal spatial organization onto the learned graph.

In summary, rotating the graph during learning eliminated a stable external reference frame, yet this manipulation was insufficient to prevent spatial coding. In Experiment 2 we subjected both findings to a stronger manipulation by eliminating consistent spatial information altogether through stronger layout randomizations.

## Experiment 2

### Materials and methods

#### Participants

Sixty-two participants were recruited in two batches of about 30 participants through Prolific.com between 7 January and 27 April 2025, applying the same selection criteria and the same compensation rate as in Experiment 1.

This time, 14 participants were excluded for responding “Yes” or “Maybe” (rather than “No”) in the final trial when asked whether they had used any form of documentation. Five additional participants were excluded due to missing data in Day 1, Day 2, or both sessions. This resulted in a sample size of 43 participants (30 female, 13 male; *M*_age_ = 33.7; *SD*_age_ = 10.7; age range = 18–55 years) for most analyses.

However, similar to Experiment 1, we had to exclude an additional 8 participants analyses involving the Arena task for not connecting the graph such that all nodes were reachable. This yielded a slightly different sample size of 35 participants (23 female, 12 male; *M*_age_ = 34.4; *SD*_age_ = 10.9; age range = 18–55 years) for these analyses.

The study was approved by the SISSA Ethics Committee, and all participants provided informed consent prior to participation.

#### Experimental design, tasks, timeline and software

Participants learned the same graph as in Experiment 1. But instead of a single randomly rotated layout with constant path and Euclidean distances, we generated 500 random graph layouts on a grid of 110-pixel spacing (Fig 4a) within a circular area of radius 410 pixels, only constrained to avoid edge crossings and node overlaps. In the Learning task, each participant encountered a random selection of 420 layouts—210 layouts for searching the bee and 210 for drawing the connection for each one of the 210 trials. Six exemplary layouts are shown in Fig 4b. Apart from this modification, the experimental design, tasks, timeline and software were identical to those described in Experiment 1.

**Fig 4.**
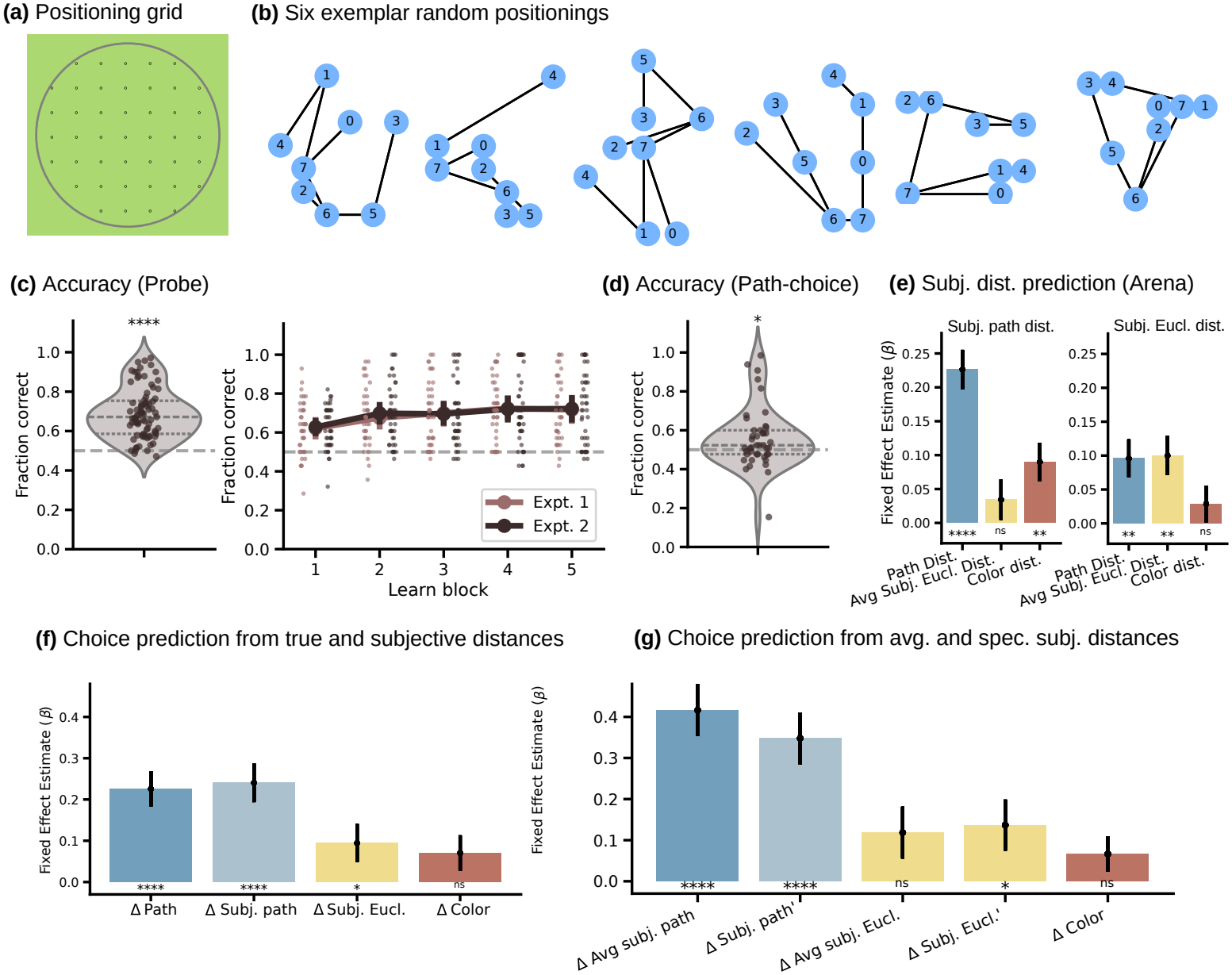
Experiment 2 results. **(a)** The graph was displayed on a 2D environment with nodes randomly positioned on a grid within a circular radius. **(b)** Six exemplar random layouts of the graph presented during learning. **(c)**, Accuracy in the Probe task was well above chance and increasing across learning blocks, very similarly to Experiment 1. **(d)** In the Path-choice task, accuracy was reliably above chance. **(e)** In the Arena task, subjective path distances were predicted by path distances, whereas subjective Euclidean distances were predicted by both path and average subjective Euclidean distances. **(f)** Subjective Euclidean distances significantly predicted choices in a mixed-effects model, even when controlling for true path distances. **(g)** Only the idiosyncratic effect of subjective Euclidean distances remained when decomposed into a shared component (Δ Avg. subj. Euclid.) and a subject-specific component (Δ Subj. Eucl.’). Small dots are individual participants. Point plots show means ±95% CIs; bar-plot error bars show ±1 SE; violin plots the distribution of participant estimates with median (dashed line) and interquartile range (dotted line). Significance: ^ns^not significant, ^+^*p <* .10, \**p <* .05, \*\**p <* .01, \*\*\**p <* .001, \*\*\*\**p <* .0001. All *t*-tests are two-tailed.

#### Data analysis

The analysis closely followed the procedures used in Experiment 1, with the added use of two-sided independent *t* tests to compare accuracy across experiments. Another difference was that Euclidean distances experienced during learning did not correspond to a stable spatial structure, and thus could not serve as predictors. We therefore focused on average Euclidean distances (the averaged 420 sets of pairwise Euclidean distance each participant had encountered during learning) and subjective Arena-based distances, including leave-one-out averaged subjective distances (the average of all other participants’ reconstructions, excluding the predicted participant). Full model specifications for the logistic and linear mixed-effects analyses are provided in the Supplementary (S3 Table, S4 Table).

## Results

### Graph learning was robust despite randomized layouts

In the Probe task, mean accuracy was well above chance (69.30%, *t*(42) = 9.22, *p <* .001, d = 1.4, 95% CI [0.65, 0.74]; Fig 4c left) and not significantly different from accuracy in Experiment 1 (*t*(81) = *−*0.24, *p* = 0.814, BF_10_ = 0.23, *d* = 0.05, 95% CI [-0.06, 0.05]), not even across learning blocks (Fig 4c right), indicating that randomizing the layout on every trial did not impair learning of the graph’s connectivity.

### Shortest-path judgments were driven by connectivity

In the Path-choice task, participants performed above chance (55.84%, *t*(42) = 2.45, *p* = .018, 95% CI [0.51, 0.61]; Fig 4d) and not significantly different from Experiment 1 (*t*(81) = 0.97, *p* = .333, BF_10_ = 0.35, *d* = 0.21, 95% CI [-0.03, 0.1]).

When modeling choices in a logistic mixed effects model, Path distance differences between nodes strongly predicted choices (*β*_ΔPath_ = 0.23 (SE = 0.04), z = 5.92, *p <* .001; OR = 1.25, 95% CI [1.16, 1.35]) confirming the reliance on graph structure, but also color differences (included to control for perceptual similarity effects) showed a small effect (*β*_ΔColor_ = 0.096 (SE = 0.04), z = 2.53, *p* = .012, OR = 1.10, 95% CI [1.02, 1.19]; S3 Table, Model 1).

Spatial biases could, in principle, reflect participants’ internal averaging of Euclidean distances encountered during learning. However, a model including average Euclidean differences as the sole predictor did not account for choices (*β*_ΔAvgEucl_ = *−*0.062 (SE = 0.038), z = −1.64, *p* = .101; OR = 0.94, 95% CI [0.87, 1.01], S3 Table, Model 2).

Average Euclidean differences became statistically reliable only when entered alongside path differences (*β*_ΔAvgEucl_ = *−*0.166 (SE = 0.04), z = −4.03, *p <* .001; OR = 0.85, 95% CI [0.78, 0.92]; S3 Table, Model 3). However, this pattern indicates a statistical artifact known as suppression effect, whereby Euclidean distance primarily adjusts for variance shared with path distance rather than independently predicting choices [37, 38].

Thus, up to this point, responses appeared to reflect connectivity alone, with no meaningful spatial bias evident from averaged layouts.

### Arena reconstructions revealed a subtle connectivity-space dissociation

In the Arena task, participants first placed nodes freely and then connected them according to the learned graph, yielding subjective Euclidean and subjective path distances, respectively. The two measures correlated moderately (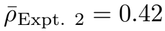, *t*(34) = 6.80, *p <* .001, 95% CI [0.30, 0.55]). The correlation was higher than in Experiment 1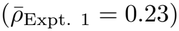, although the difference was not significant (*t*(64.3) = *−*1.47, *p* = .148, *BF*_10_ = 0.619, 95% CI [-0.53, 0.08], d = 0.36). The higher correlation between subjective Euclidean and path distance is likely to come from the fact that there was no reliable spatial information in this new experiment, so it is only natural that participants might build spatial information from the graph more directly.

Nevertheless, data show that subjective path and Euclidean distances dissociate with respect to connectivity and spatial information. Indeed, subjective path distances correlated with true path distances (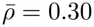,*t*(34) = 4.81, *p <* .001, 95% CI [0.17, 0.42]) and more weakly with average subjective Euclidean distances (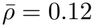, *t*(34) = 2.65, *p* = .012, 95% CI [0.03, 0.20]; difference: *W* = 129, *p* = .002, *r* = 0.59). Conversely, subjective Euclidean distances correlated with both true path distances (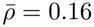, *t*(34) = 2.69, *p* = .011, 95% CI [0.04, 0.28]) and average subjective Euclidean distances (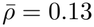, *t*(34) = 3.70, *p <* .001, 95% CI [0.06, 0.21]), and neither with a reliable difference (*W* = 266, *p* = .432). Linear mixed-effects models confirmed this dissociation. Subjective path distances were strongly predicted by true path distances (*β*_Path dist._ = 0.226 (SE = 0.03), *t*(944.3) = 7.83, *p <* .001, 95% CI [0.17, 0.28],) but not by averaged subjective Euclidean distances (*β*_AvgSubjEuclDist_ = 0.034 (SE = 0.03), *t*(966.4) = 1.13, *p* = .258, 95% CI [–0.03, 0.10]; Fig 4e; Model 1 in S4 Table). The control predictor color also had a positive effect (*β*_ColorDist_ = 0.09 (SE = 0.03), *t*(942.1) = 3.23, *p* = .001, 95% CI [0.04, 0.14]). Conversely, subjective Euclidean distances were predicted by both true path distances (*β*_PathDist_ = 0.096 (SE = 0.03), *t*(943.5) = 3.44, *p <* .001, 95% CI [0.04, 0.15]) and average subjective Euclidean distances (*β*_AvgSubjEuclDist_ = 0.10 (SE = 0.03), *t*(959.2) = 3.40, *p <* .001, 95% CI [0.04, 0.16]; Fig 4e; Model 2 in S4 Table; a corresponding linear mixed-effects analysis for Experiment 1 is reported in S2 Table), whereas color was not (*β*_ColorDist_ = 0.029 (SE = 0.03), *t*(942.1) = 1.07, *p* = .284, 95% CI [–0.02, 0.08]).

Thus, unlike Experiment 1, the random layout manipulation led Arena reconstructions to reflect an integration of connectivity and spatial information, rather than path distance alone. Yet, subjective path and Euclidean distances still captured partially distinct components of the representation. This raises a key question: was a spatial embedding constructed only when participants were explicitly prompted in the Arena task, or, like in Experiment 1, a spatial code already emerged early in memory, during learning or path choice?

### Subjective Euclidean structure biased shortest-path decisions

To distinguish between these possibilities, we asked whether subjective Euclidean distances predicted path-choice behavior over and above true and subjective path distances. If a spatial format emerged only in response to the Arena task, subjective Euclidean distances should not explain additional variance in Path-choice decisions once true and subjective path distances are controlled for. In contrast, if the spatial format was already constructed during the Path-choice task, subjective Euclidean distances should account for additional variance in it.

To test this, we included subjective path and subjective Euclidean differences in the logistic model alongside true path and color differences. This yielded a large improvement in model fit (ΔAIC = 37.7; S3 Table, Models 4 and 5) with both subjective predictors predicting additional variance. Subjective path differences showed a strong effect (*β*_ΔSubjPath_ = 0.241 (SE = 0.05), z = 5.11, *p <* .001; OR = 1.27, 95% CI [1.2, 1.4]), while subjective Euclidean differences contributed more modestly (*β*_ΔSubjEucl_ = 0.09 (SE = 0.05), z = 2.07, *p* = .039; OR = 1.10, 95% CI [1.0, 1.2]; Fig 4f; S3 Table, Model 5; for further comparison, a model with subjective distances alone also improved model fit compared to the true model with *Delta*AIC = 12.7; in S3 Table, Models 4–6.) The effect of subjective path differences may be explained by them primarily capturing distortions in participants’ memory of graph connectivity. But the persistence of subjective Euclidean effects even after controlling for true and subjective path differences indicates that participants imposed an additional metric organization on the graph. This spatialization deviated from the true layout, yet it was systematic enough to guide inference and to be recovered in the Arena task.

Was this spatial effect shared across participants or largely participant-specific? To address this, we decomposed subjective Euclidean distances into shared and idiosyncratic components. This analysis showed that the shared component was not significant (*β*_ΔAvgSubjEucl_ = 0.118 (SE = 0.06), *z* = 1.89, *p* = .059; OR = 1.13, 95% CI [1.0, 1.3]) but the idiosyncratic component was (*β*_ΔSubjEucl′_ = 0.14 (SE = 0.06), *z* = 2.19, *p* = .028; OR = 1.15, 95% CI [1.0, 1.3]; Fig 4g; S3 Table, Model 7). This pattern indicates that subject-specific spatial embeddings shaped inference. (For the corresponding decomposition of Experiment 1 data, see S1 Table, Model 5, where shared and idiosyncratic parts of subjective path and Euclidean differences were both significant, all *p ≤* .039.)

In conclusion, even in the absence of reliable spatial cues during learning, spatial structure re-emerged internally in memory and shaped graph-based reasoning. Participants appeared to spatialize the graph spontaneously, and were doing so in a manner that was largely idiosyncratic across individuals.

## Discussion

Experiment 2 tested whether spatial biases in graph memory persisted when consistent spatial information was absent. Unlike in Experiment 1, where pairwise Euclidean distances were constant across trials, pairwise Euclidean distances in Experiment 2 varied randomly between each trial, thereby preventing participants from using reliable spatial cues. Nevertheless, we found evidence that spatial structure continued to influence memory: Because subjective Euclidean distances from the Arena reconstructions predicted Path-choice judgments beyond true and subjective path distances, spatial structure may have emerged in memory, during inference and likely already during learning—despite being unnecessary for successful performance in either phase.

Participants therefore appear to default to spatialization as a strategy for organizing relational structure. The predominantly idiosyncratic nature of these representations moreover suggests that spatialization is an individual-specific process, arising from internally generated organizational strategies rather than from a common spatial template.

## General discussion

Relational memory involves learning connections between elements; whether these connections are represented in spatial or non-spatial formats remains contested. We asked whether relational knowledge learned from spatial displays is retrieved purely in terms of connectivity, or whether learners also encode and rely on spatial organization—even when space is unnecessary for the task and inconsistent or misleading during learning.

To test this, we manipulated the stability of spatial layouts during graph learning. In Experiment 1, the graph layout was stable up to rotation: individual nodes changed position across trials, but pairwise distances remained constant. In Experiment 2, the layout was fully randomized across trials, so that even the distance between any two nodes changed unpredictably. Despite these differences, the two experiments yielded strikingly similar results. Participants learned the graph structure, but they also embedded the nodes in a spatial layout—already in Experiment 1 and even in Experiment 2. This layout was internally constructed and, at least partly distinct from connectivity. Together, these findings indicate that spatial organization is not an incidental byproduct of relational learning, but a robust and spontaneously generated representational format that coexists with, and shapes the use of, connectivity-based knowledge.

Our findings do not challenge connectivity representations per se [39]. Participants predominantly learned and responded in terms of the graph’s connectivity, as the task required. This is consistent with prior studies demonstrating robust graph learning through repeated co-occurrence [40–42], temporal transitions [21, 43], or probabilistic sequences [22, 23]. However, our findings also show that parallel representational structures can be acquired implicitly [29]. Such structures may derive, in part, from pre-existing knowledge, including semantic or perceptual associations, as suggested by the occasional color effects observed in our experiments [44]. Yet because we deliberately minimized the relevance and stability of the spatial structure, and spatial effects nonetheless persisted, space appears to play a central role.

The layout effects in Experiment 1 may partly reflect humans’ strong tendency to automatically detect and exploit statistical regularities in the environment, even when those regularities are task-irrelevant and largely unconscious [45–47]. However, this account cannot explain Experiment 2, in which no stable spatial regularities were available, and the subjective effects in both experiments indicate that spatial structure was constructed internally—at least during the Path-choice task and potentially already during learning. Space thus appears to function as an important organizational principle that learners spontaneously impose on relational knowledge, with systematic consequences for inference and decision-making.

A central proposal of contemporary cognitive-map theories is that principles of spatial organization provide a domain-general representational format that also structures non-spatial, discrete relational knowledge [30, 31]. Support for this view comes from two directions. Empirically, learning discrete relations has been shown to give rise to map-like, low-dimensional representations of abstract knowledge [22, 41, 48]. Theoretically, comparative work on the evolution of hippocampal circuitry [49, 50] suggests that mechanisms originally serving navigation through physical space were later co-opted to navigate relational and mnemonic spaces [51]. Our findings, however, do not support a purely spatial representation of graph knowledge: graph-based path distance explained path choices most strongly, whereas Euclidean distance contributed additional variance. Relational knowledge thus appears to preserve its graph-topological structure while also carrying a spatial organization. This coexistence is consistent with accounts that question the primacy of spatial coding in human hippocampal memory and propose graph-like alongside map-like representations [16, 29, 52].

In simulated navigation, path and Euclidean distances have been associated with dissociable medial temporal lobe regions: posterior hippocampal activity reflected distance along the path, whereas entorhinal activity correlated with Euclidean distance [53]. However, whether graph and Euclidean distance—as defined in the present study—are cleanly dissociable within hippocampal subregions remains an open question. Existing evidence suggests that such dissociations are subtle and difficult to resolve with fMRI, as both spatial and non-spatial relational information recruit overlapping hippocampal–entorhinal circuitry [29].

From a computational perspective, both connectivity and incidentally acquired spatial representations could be learned through Hebbian mechanisms, based on either symmetric [54, 55] or asymmetric, time-dependent associations [56, 57]. The observed idiosyncrasies in the constructed spatial representations may reflect heterogeneous layout-optimization heuristics (e.g., minimizing edge crossings, maximizing angular resolution, or enforcing symmetry; [25]), applied either post hoc [26] or gradually during learning [27, 28]. Factors such as exposure sequence, prior expectations, and accumulated reconstruction noise may have further amplified these idiosyncrasies.

Future computational work could formalize how relational learning gives rise to parallel spatial organization, how such structure constrains inference, and how individual differences shape spatialization. Such models should capture three properties of the spatial structure observed here: it (i) is recoverable in the absence of stable spatial input, (ii) coexists with connectivity-based information, and (iii) influences inference even when normatively irrelevant.

Several limitations of the present study should be acknowledged. First, we used a relatively small, planar tree graph, which is easy to embed in two dimensions without edge crossings. Whether similar spatial biases generalize to larger, more complex, and non-planar graphs, and therefore to relational memory more broadly, remains an open question [1]. Second, learning was based on visual displays, akin to diagrams, geographic maps, or transit maps in real-world contexts [58, 59]. This may have encouraged spatialization, given the obvious link between such displays and one of the most conspicuous ways in which we experience and think about space in everyday life. Future work could explore these phenomena in perceptual channels that are less inherently spatial (e.g., auditory), or in navigation paradigms in which space is manipulated by introducing teleportation points [13, 60, 61], non-Euclidean distortions [14, 62, 63], or roadblocks that alter the length of available paths [64]. Third, task order was fixed in our paradigm, with the Path-choice task preceding the Arena task to avoid inducing explicit spatial strategies during inference. Although this leaves open the possibility that the Arena reconstructions were influenced by prior path choices, such carryover would likely have increased integration rather than dissociation in the Arena task, making our evidence for representational separation conservative. Finally, minor color-based effects emerged in Experiment 2, potentially reflecting additional heuristics when spatial information was unstable. Although these effects cannot account for the spatial bias, they might offer a window into other simple perceptual decision heuristics—such as preferring visually straighter or less circuitous paths.

Beyond graph learning, the question of whether relational knowledge is organized as a graph or as a space recurs across cognitive domains, from social networks [65] to lexical memory [66]. Classic [67, 68] and more recent [69–71] models represent conceptual knowledge as a graph: DOG is linked to CAT through the shared category ANIMAL, and EAT to RICE, but not to CLOUD, through co-occurrence in language. Other models place concepts in a metric space [72–74] or derive such a space from graph structure [20, 28, 75], and which format better accounts for language use and memory judgments remains debated [76]. Semantic memory is far more complex than the small graph studied here, yet our finding that learners spontaneously impose spatial structure on graph knowledge suggests that the two formats need not be alternatives: conceptual knowledge, too, may rely on graph-based and spatial representations at the same time.

In conclusion, learners spontaneously spatialize graphs, even when space is irrelevant or misleading, and this spatial structure biases inference alongside graph knowledge—suggesting that spatial organization is a fundamental, though not exclusive, principle of relational memory.

## Supporting information

**S1 Text. Supplemental Methods**.

**S1 Table. Logistic mixed-effects model specifications, fit statistics, VIFs, and predictor correlations for the Experiment 1 Path-choice task**.

**S2 Table. Linear mixed-effects model specifications, fit statistics, VIFs, and predictor correlations for the Experiment 1 Arena task**.

**S2 Text. Free responses in Experiment 1**.

**S3 Table. Logistic mixed-effects model specifications, fit statistics, VIFs, and predictor correlations for the Experiment 2 Path-choice task**.

**S4 Table. Linear mixed-effects model specifications, fit statistics, VIFs, and predictor correlations for the Experiment 2 Arena task**.

**S3 Text. Free responses in Experiment 2**.

